# Tracking the life cycles of diverse maize inbreds in 3D

**DOI:** 10.64898/2026.12.18.775327

**Authors:** Zhongjie Ji, Bedrich Benes, Yufeng Ge, James C. Schnable

**Affiliations:** Center for Plant Science Innovation, University of Nebraska–Lincoln, Lincoln, NE 68588, USA; Department of Computer Science, Purdue University, West Lafayette, IN 47907, USA; Department of Biological Systems Engineering, University of Nebraska–Lincoln, Lincoln, NE 68583, USA; Department of Agronomy and Horticulture, University of Nebraska–Lincoln, Lincoln, NE 68583, USA

**Keywords:** *Zea mays*, plant phenomics, high-throughput phenotyping, multi-view RGB imaging, 3D reconstruction, longitudinal phenotyping, plant architecture

## Abstract

**Background:** High-frequency longitudinal phenotyping datasets combining multi-view RGB imaging with reconstructed three-dimensional (3D) plant architecture remain limited, especially those spanning vegetative through reproductive development.

**Findings:** We generated a near-life-cycle phenotyping dataset for 20 representative maize genotypes using the Greenhouse Innovation Center high-throughput phenotyping facility at the University of Nebraska–Lincoln. Plants were imaged at one- to two-day intervals, with ten side-view images and one top-view RGB image acquired per imaging session. The multi-view images were used to computationally reconstruct 3D voxel representations via a voxel-carving approach. From the RGB images and reconstructed 3D models, we derived longitudinal phenotypes, including plant height, leaf number, voxel-based geometric traits, and skeleton-derived architectural traits such as leaf angle, phyllotaxy, and leaf internode distance. The dataset also includes anthesis timing and endpoint dry biomass measurements.

**Conclusions:** This dataset provides longitudinal multi-view RGB images, reconstructed 3D plant representations, and derived phenotypic measurements for 20 representative maize genotypes, supporting the development and benchmarking of methods for plant image analysis, 3D reconstruction, temporal phenotyping, and plant architecture quantification.

## Data Description

Longitudinal phenotyping captures how plant traits change over time rather than at a single developmental stage. Time-series observations record developmental events such as leaf emergence, changes in plant architecture, and senescence, and can therefore be used to characterize growth trajectories and developmental timing (An et al., 2017; Adak et al., 2024). These dynamic traits have also been used to investigate the genetic basis underlying temporal variation in trait expression (Miao et al., 2020; Adak et al., 2024).

RGB imaging is widely used in plant phenotyping because it is accessible, provides intuitive visual information, and enables relatively simple and scalable data acquisition. With advances in deep learning, computer vision models have enabled the extraction of phenotypic information from two-dimensional (2D) RGB images, ranging from organ segmentation and detection to leaf counting and morphological trait estimation (Miao et al., 2021). However, 2D images are affected by occlusion and perspective distortion, making it difficult to recover true 3D plant structure, especially at later growth stages when leaves increasingly overlap (Gibbs et al., 2016; Paulus, 2019). Imaging plants from multiple viewpoints provides richer structural information that can be used to reconstruct 3D plant architecture (Lou et al., 2014; Jay et al., 2015). Reconstructed 3D plant models also enable the quantification of architectural traits, such as volume, leaf orientation, and spatial canopy structure, that are difficult to characterize from individual 2D images alone (Wang et al., 2020; Paturkar et al., 2022). Voxel carving provides a computational approach for reconstructing 3D plant structure from calibrated and segmented multi-view RGB images. The resulting voxel representations can be used to quantify geometric traits and to derive architectural traits through subsequent skeletonization (Gaillard et al., 2020b,a).

Existing maize phenotyping datasets generally provide either dense longitudinal RGB imaging with limited viewing angles (Liang et al., 2018; Wang et al., 2023) or detailed 3D representations with limited longitudinal coverage (Das Choudhury et al., 2020; Schunck et al., 2021; Kimara et al., 2026). Consequently, datasets that combine dense temporal sampling with multi-view RGB observations suitable for direct 3D reconstruction across an extended period of maize development remain limited.

Here, we present a high-frequency longitudinal phenotyping dataset of 20 representative maize genotypes, with four biological replicates per genotype. Plants were imaged over a 76-day period (15–90 days after planting, DAP), typically at one- to two-day intervals, spanning vegetative through reproductive development using the LemnaTec 3D Scanalyzer system at the University of Nebraska–Lincoln Greenhouse Innovation Center. Each imaging session consisted of ten side-view RGB images and one top-view image acquired at a resolution of 4,383 × 6,756 pixels, resulting in approximately 1.5 TB of raw image data.

The dataset includes raw multi-view RGB images together with reconstructed 3D voxel models and plant skeletons. Derived traits, including leaf angle, phyllotaxy, and leaf internode distance, were calculated from the skeletons. Anthesis dates determined by visual annotation of the images and endpoint component dry biomass measurements are also included.

## Methods

The study was conducted at the Greenhouse Innovation Center, University of Nebraska–Lincoln, using the LemnaTec 3D Scanalyzer system (Ge et al., 2016). This facility features four imaging chambers capable of capturing RGB, thermal infrared, hyperspectral, and fluorescence images. The experiment included 20 representative maize genotypes (Table 1), including B73, Mo17, W22, CML247, PH207, EP1, F7, and HP301, representing stiff-stalk, non-stiff-stalk, Iodent, tropical, popcorn, European flint, and sweet corn subpopulations (along with one unclassified line). Four biological replicates were grown per genotype.

**Table 1.** Maize genotypes included in the longitudinal phenotyping dataset and their assigned subpopulations.

| **Genotype** | **Subpopulation** | **Genotype** | **Subpopulation** |
|---|---|---|---|
| B65 | Non-Stiff Stalk | PH207 | Iodent |
| B73 | Stiff Stalk | PHT73 | Unclassified |
| B104 | Stiff Stalk | R227 | Stiff Stalk |
| CML247 | Tropical | R229 | Stiff Stalk |
| DK8F196 | Stiff Stalk | T146 | Sweet Corn |
| EP1 | European Flint | T234 | Non-Stiff Stalk |
| F7 | European Flint | T9 | Sweet Corn |
| HP301 | Popcorn | VA59 | Non-Stiff Stalk |
| Mo17 | Non-Stiff Stalk | W22 | Non-Stiff Stalk |
| NC310 | Stiff Stalk | W117HT | Non-Stiff Stalk |

Uniform germination conditions were achieved using a standardized soil formulation in identically sized pots with consistent soil weight. On July 15, 2024, three seeds were sown per pot. Following germination, seedlings were thinned to a single vigorous plant per pot to standardize subsequent observations and measurements. Prior to transfer to the Scanalyzer system, pots were manually watered to saturate the soil and promote seedling establishment. Additionally, four empty pots were included as blank references to account for background effects.

At 15 DAP (July 30, 2024), the pots were transferred to the Scanalyzer’s automated conveyor belt system, initiating a regimen of automated watering and plant imaging at one- to two-day intervals under controlled greenhouse conditions throughout the experiment. At 31 DAP, two to three senescent basal leaves were manually removed from each plant to prevent leaves from becoming caught in the conveyor belt and imaging machinery.

In this study, we primarily focused on RGB data and analyses derived from these images. RGB images were collected at one- to two-day intervals from July 30 to October 13, 2024 (15–90 DAP). During each imaging session, ten side-view images were captured at rotation angles of 0°, 36°, 72°, 90°, 108°, 144°, 216°, 252°, 288°, and 324°, together with one top-view image. All images were acquired using a Prosilica GT6600 camera at a resolution of 4,383 × 6,756 pixels. At the conclusion of the experiment, all surviving intact plants were harvested for biomass analysis, excluding a few individuals that experienced early green snap or wilting-induced breakage. Harvested plants were partitioned into stems, leaves, and cobs, oven-dried, and weighed to determine component dry biomass. Anthesis timing was manually scored for each plant through visual inspection of the RGB images. Silking was not recorded because silk emergence could not be reliably distinguished in the images. The overall image-processing and phenotyping workflow is summarized in Figure 1.

**Figure 1.**
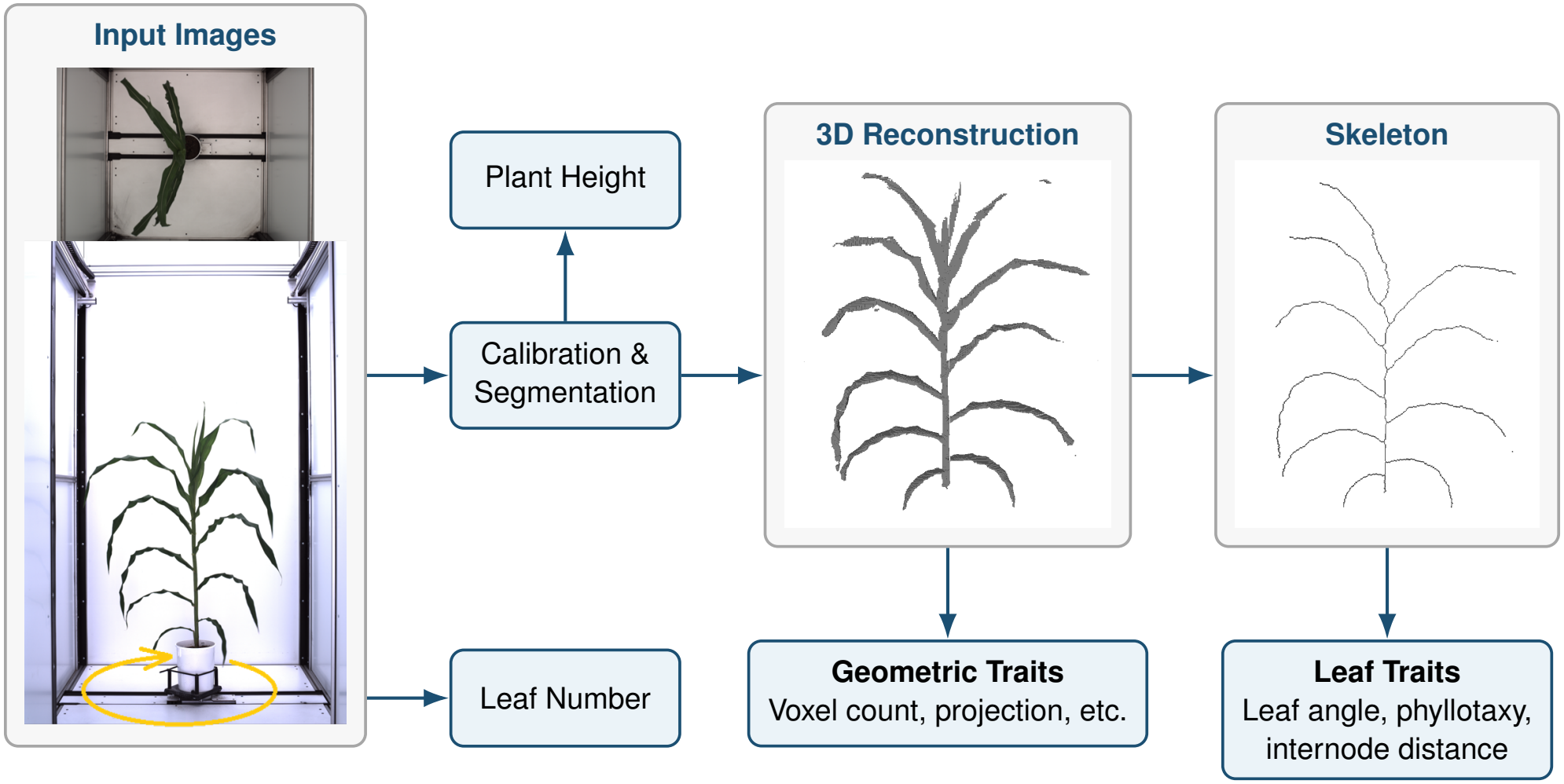
Overall workflow of image-based maize phenotyping. Multi-view input images (one top view and ten side views) are processed for camera calibration and plant segmentation. Leaf number is extracted directly via leaf-tip detection, whereas calibrated, segmented images are used to estimate plant height and generate 3D voxel reconstructions, enabling geometric and skeleton-based architectural trait extraction.

We implemented the Faster R-CNN-based leaf-tip counting-by-detection framework described by Miao et al. (2021), following their original methodology and using their publicly available training dataset as a foundation. Because the original pretrained weights were unavailable, the model was retrained for this study. To exploit the morphological similarity between sorghum and maize, sorghum images from the original dataset were incorporated during the initial training stages to enhance feature representation, while validation was performed exclusively on 10% of the maize dataset to evaluate species-specific accuracy. The model was trained using annotated bounding boxes for individual intact and damaged leaf tips with a ResNet-50 backbone and standard Faster R-CNN training parameters, and was then applied to our maize dataset to extract leaf counts.

Three-dimensional reconstructions of maize plants from calibrated multi-view RGB images were generated using the voxel-carving methods described by Gaillard et al. (2020a,b, 2023). First, images captured from multiple angles were calibrated to correct for potential misalignment between the pots and the turntable’s axis of rotation, as well as between the camera’s optical center and the rotation axis. A previously trained segmentation model (Gaillard et al., 2020b) was then employed to remove the background and isolate plant pixels. The calibrated and segmented images were also used to estimate plant height by counting vertical pixels from the pot rim to the highest point of the plant and converting this pixel distance to physical height (cm).

Reconstructions were generated on a 512^3^ voxel grid covering an approximately 2 m × 2 m × 2 m volume. Reconstruction quality was assessed using the Dice coefficient by comparing the segmented plant masks with projections of the reconstructed model, and failed reconstructions were discarded. For each retained reconstruction, we calculated total voxel count, surface voxel count, and orthographic projection area. Plant skeletons were extracted from the reconstructed voxel models using the previously described iterative thinning and post-processing pipeline (Tross et al., 2021; Davis et al., 2025). The resulting skeletons were refined to reconnect disconnected components, remove spurious branches, and distinguish stem and leaf structures. Skeleton quality was subsequently evaluated following Davis et al. (2025) before extracting skeleton-derived architectural traits.

Leaf orientation was calculated from the reconstructed plant skeletons following Tross et al. (2021); Davis et al. (2025). Principal component analysis (PCA) was used to define the main axis of the stem and a perpendicular reference axis from the 3D coordinates of stem voxels. These axes were then used to calculate leaf polar (0°–180°) and azimuthal (0°–360°) angles. Differences in azimuth between consecutive leaves were used to calculate phyllotaxy, and the positions of successive leaf attachment points along the stem were used to calculate leaf internode distance. Individual leaves were numbered according to their attachment height along the stem. Skeleton extraction became less reliable at later developmental stages as leaf morphology changed with increasing drooping and senescence; therefore, we restricted skeleton-derived trait analysis to 15–50 DAP.

Throughout the experiment, plants were monitored across the growth cycle; however, stem breakage and premature plant death occurred in several individuals. Specifically, stem brittleness resulted in stem breakage in two DK8F196 plants and one B73 plant, while five additional plants—all four biological replicates of T146 and replicate 1 of T9—died and broke off well before final harvest, leaving no harvestable biomass. These events resulted in empty pots and missing observations at later developmental stages, although all data collected before stem breakage or plant death were retained.

## Data Records and Organization

The raw RGB images are distributed as separate TAR archives organized by genotype and biological replicate. Within each archive, each imaging-session folder corresponds to one plant at one imaging time point and contains the 11 RGB images acquired during that session. The original imaging-session folder names are preserved within the TAR archives and encode metadata including the phenotyping start date, genotype, biological replicate, and image acquisition date and time.

The reconstructed 3D voxel models, plant skeletons, and derived architectural traits (including leaf angle, phyllotaxy, and leaf internode distance) are packaged together in a single compressed `.tar.zst` archive. Each reconstructed-data directory uses the same imaging-session identifier as its corresponding raw RGB image directory.

Additional manually collected phenotypes are provided in a separate CSV file. These measurements include anthesis timing scored from visual inspection of the RGB images and endpoint dry weights of stem, leaf, and cob components measured separately at harvest.

## Data Validation

Plant height was extracted from segmented RGB images, while leaf number was counted via the trained leaf-tip detection model (Miao et al., 2021). Overall, plant height increased rapidly during the early phenotyping period and plateaued after 55 DAP. As expected from the diverse genetic backgrounds, elongation rates and final plant heights varied substantially among genotypes. Notably, T234 and DK8F196 plants reached the vertical height limit of the imaging chamber; therefore, their recorded maximum heights do not represent the unconstrained final heights they would have reached. Between the two focal reference genotypes, Mo17 exhibited greater variance in final plant height than B73 (Figure 2A). One of the four B73 biological replicates showed a truncated height trajectory due to stem breakage approximately halfway through the experiment, after which height records for that replicate were discontinued.

**Figure 2.**
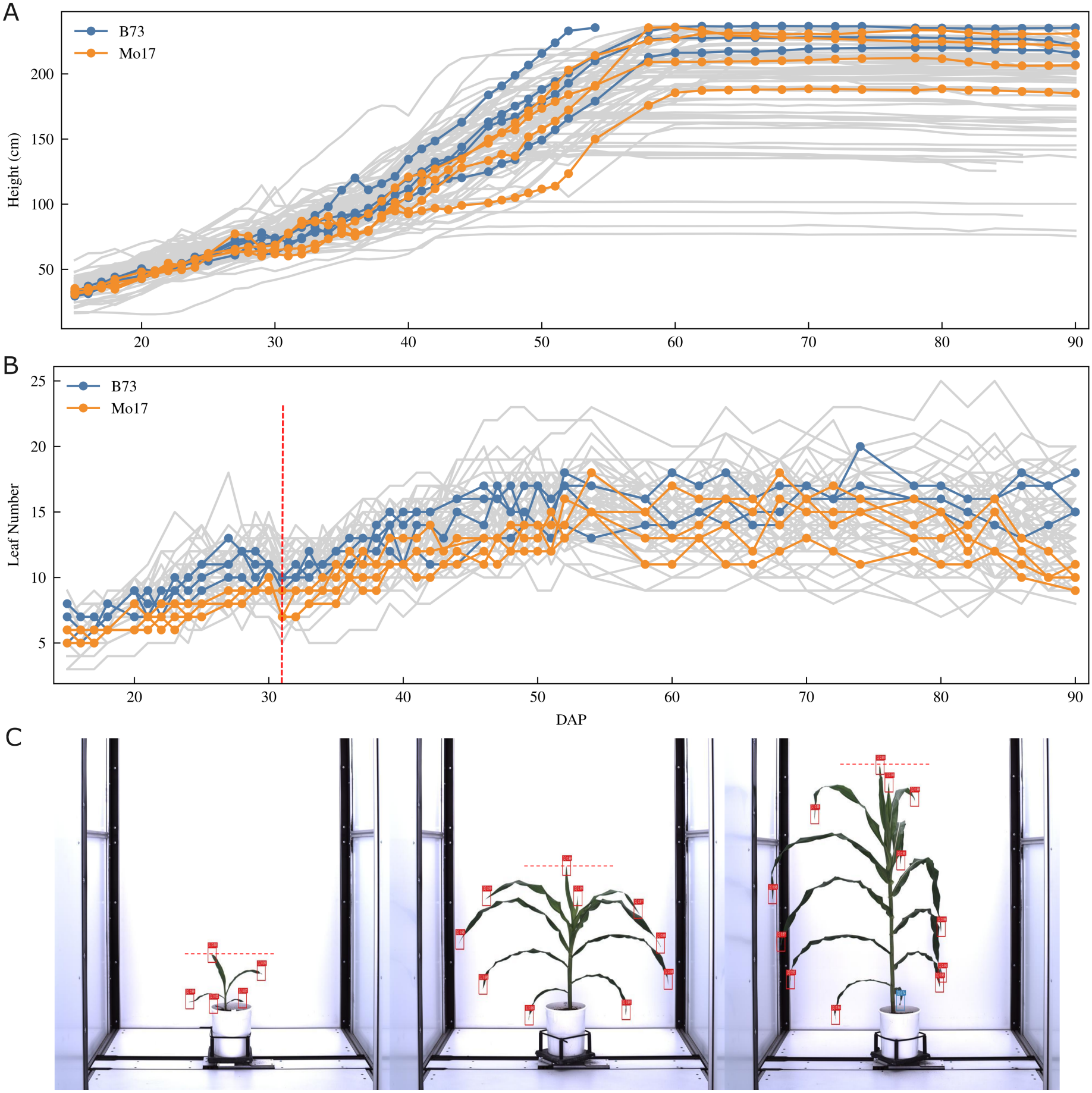
Temporal dynamics of maize growth monitored using image-based segmentation and leaf-tip detection models. Plant height and leaf number were measured across 20 genotypes with four biological replicates each. (A) Plant height over time. (B) Leaf number over time; the vertical red dashed line marks 31 DAP, when 2–3 senescent basal leaves were manually removed. (C) Representative images of a B73 plant at 15, 32, and 43 DAP. Red boxes indicate detected intact leaf tips, blue boxes indicate detected damaged leaf tips (Miao et al., 2021), and horizontal red dashed lines mark the detected plant top used for plant height estimation. In (A) and (B), B73 is highlighted in blue, Mo17 in orange, and all other genotypes are shown in gray.

Similar to plant height, leaf number increased steadily during vegetative growth (Figure 2B). A common decrease in leaf number across genotypes at 31 DAP resulted from the manual removal of senescent basal leaves. Genotypes differed in leaf emergence rate, the maximum number of leaves produced, and the time required to reach that maximum. Between the two focal reference genotypes, B73 produced slightly more leaves than Mo17, although their overall leaf emergence patterns were similar.

To assess variation in flowering time across diverse maize germplasm, we visually evaluated anthesis timing for all 20 genotypes from the image data (Figure 3A). Anthesis timing varied considerably among genotypes, ranging from approximately 42 DAP in the earliest genotype (EP1) to 68 DAP in the latest genotypes (T234 and CML247). B73 and Mo17 flowered at similar time points, at approximately 57 and 59 DAP, respectively, placing them near the middle of the range across all genotypes. For most genotypes, anthesis timing was highly consistent among biological replicates, generally occurring within a 2–3-day window. However, NC310 was an exception, with anthesis occurring at noticeably different times among replicates. Notably, T9 did not exhibit visible anthesis in the images.

**Figure 3.**
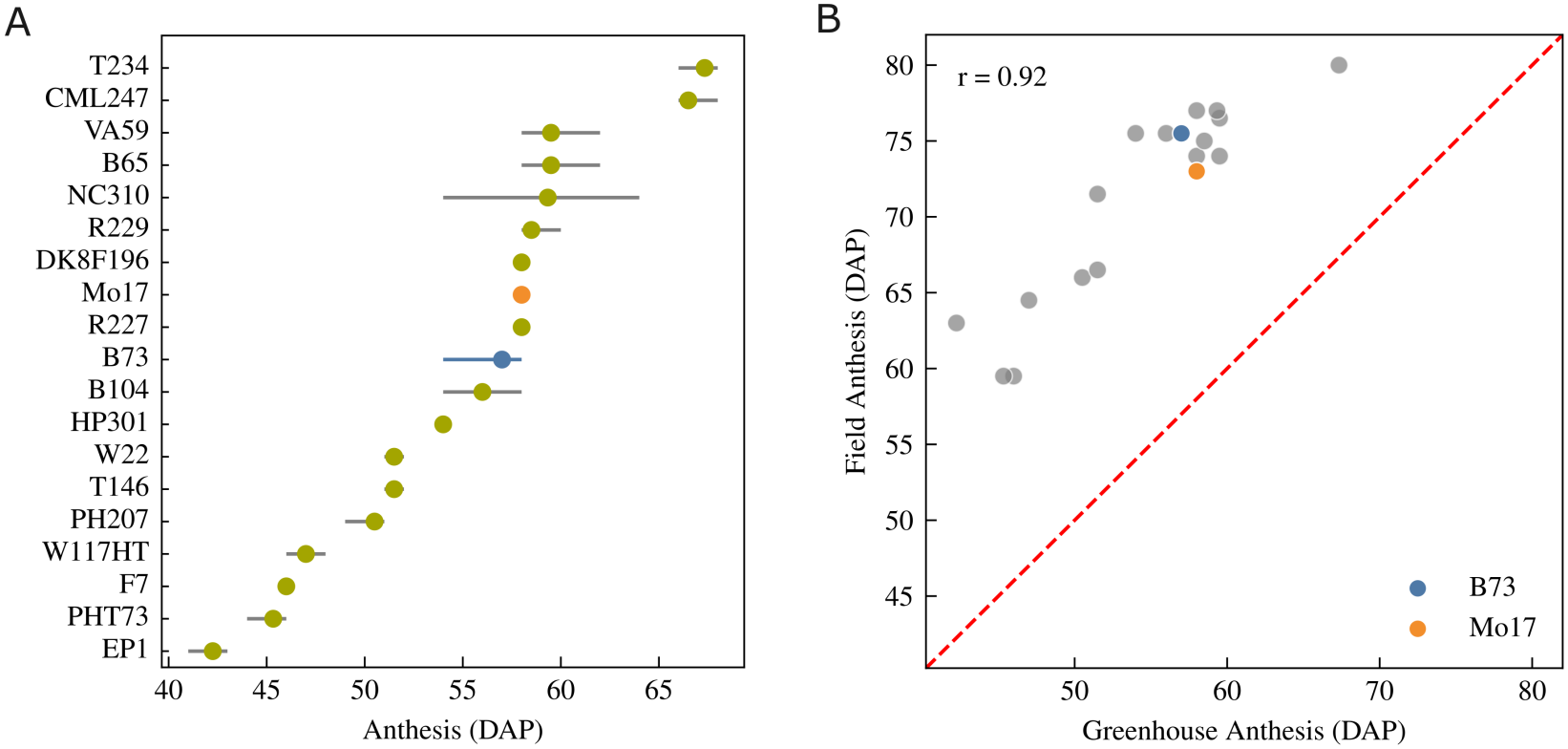
Anthesis timing across maize genotypes and its correlation between greenhouse and field environments. (A) Anthesis timing across maize genotypes. Horizontal bars indicate the range of anthesis dates across replicates for each genotype, and dots represent genotype means (B73 in blue, Mo17 in orange, and all other genotypes in olive green). (B) Relationship between greenhouse and field anthesis dates across genotypes (*r* = 0.92). The red dashed line represents the 1:1 reference line; B73 is highlighted in blue, Mo17 in orange, and all other genotypes are shown in gray.

We further compared greenhouse anthesis timing in this study with field anthesis DAP from the 2020 Nebraska (NE2020) field trial (Mural et al., 2022) and found a strong positive correlation between the two measurements (*r* = 0.92; Figure 3B). This relationship indicates that the relative ordering of anthesis timing among genotypes was consistent between the greenhouse and field environments. Notably, anthesis occurred approximately 15 days earlier in the greenhouse than in the field on average, which may be attributed to differences in temperature and photoperiod between greenhouse and field conditions (Warrington and Kanemasu, 1983; Bonhomme et al., 1994).

We conducted geometric analyses on the time-series 3D voxel reconstructions, quantifying total voxel count, surface voxel count, and orthographic canopy projection area throughout the growing period. For both total voxel count (Figure 4A) and surface voxel count (Figure 4B), genotypes displayed rapid growth during early vegetative stages before reaching plateau values by approximately 40–50 DAP. However, substantial variation was observed among genotypes in maximum canopy volume, time required to reach maximum values, and overall growth trajectories. Canopy projection area (Figure 4C) exhibited a markedly different temporal dynamic across genotypes, characterized by an initial rapid increase to peak values around 40–50 DAP, followed by a gradual decline during later developmental stages consistent with progressive leaf senescence. Genotypes differed considerably in peak projection values, timing of peak projection, and rate of subsequent decline. The reference lines B73 and Mo17 represented intermediate phenotypes among all genotypes, with B73 generally maintaining higher canopy projection values than Mo17 throughout development. These results highlight the substantial genetic diversity in canopy architectural traits among maize inbred lines.

**Figure 4.**
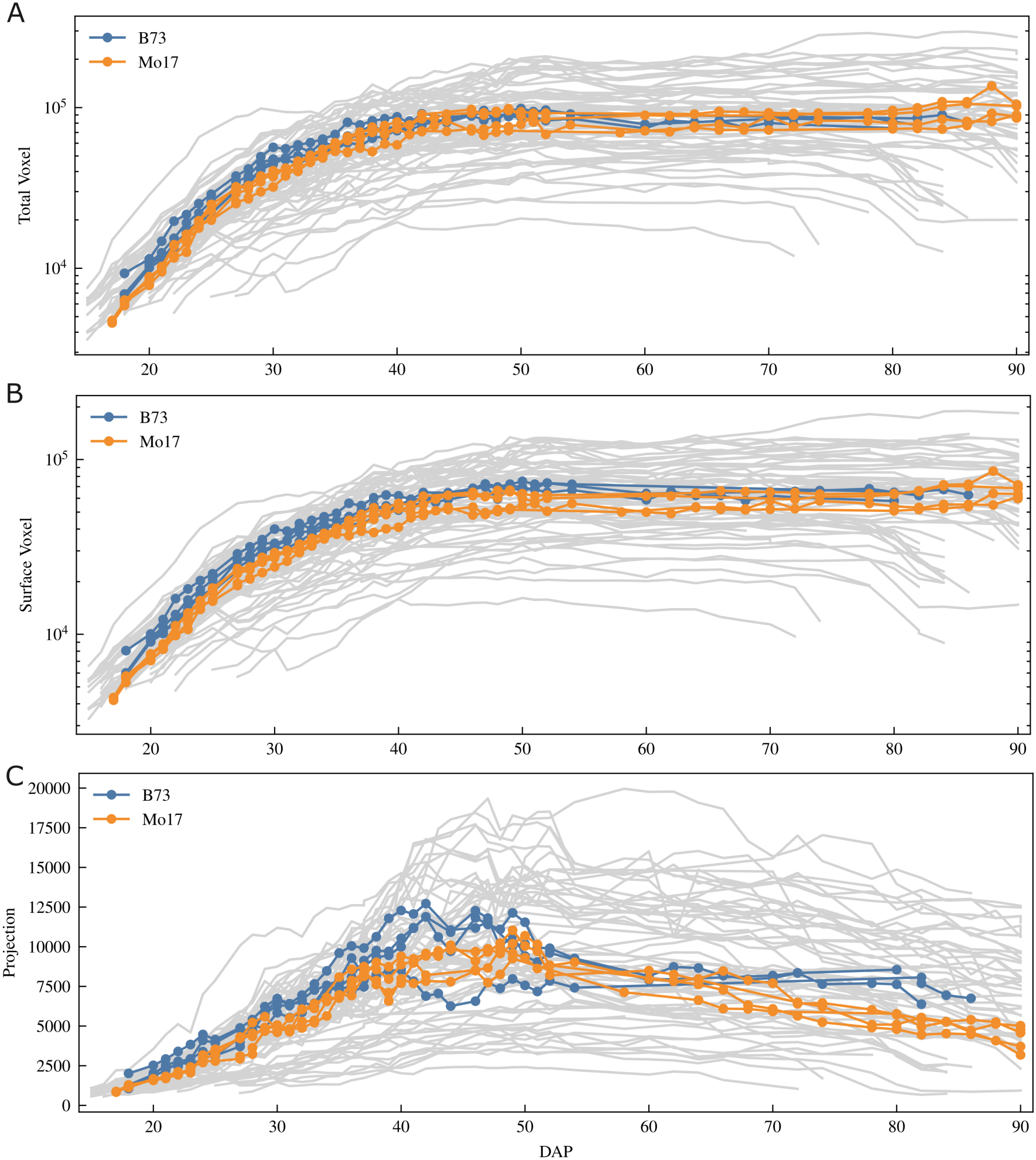
Temporal 3D reconstruction metrics of maize growth across genotypes. B73 is highlighted in blue, Mo17 in orange, and all other genotypes are shown in gray. (A) Total voxel count over time (y-axis on a logarithmic scale) from the 3D reconstructed plants. (B) Surface voxel count over time (y-axis on a logarithmic scale). (C) Orthographic projection of reconstructed plants onto the ground plane, showing projected pixel area over time.

At harvest, surviving plants from 19 genotypes (excluding T146, for which all four biological replicates died prior to harvest) were dissected into stem, leaf, and cob components to assess variation in total biomass and biomass partitioning among genotypes (Figure 5A). Considerable differences were observed in total dry mass across the germplasm panel, ranging from approximately 20 g to over 200 g. The genotypes with the largest total dry mass, B104 and R227, exhibited total dry biomass approximately 9-fold greater than that of the smallest genotype, T9, reflecting extensive genetic diversity in biomass production capacity. Beyond total biomass, the relative contribution of each plant component varied markedly among genotypes. For instance, in genotypes EP1, F7, and PH207, the cob accounted for the largest proportion of biomass (over 50%), whereas the stem contributed the largest fraction to total plant weight in most other genotypes. Leaf biomass contributed a smaller proportion of total dry weight, accounting for approximately 13–27% of total plant weight. The observed partitioning patterns may have been affected by both genotype and developmental stage at harvest; some genotypes had reached full maturity, whereas others were still in the grain-filling stage, partly reflecting differences in anthesis timing among genotypes. Growth responses may also have been affected by the greenhouse conditions, which may not have been equally suitable for all genotypes.

**Figure 5.**
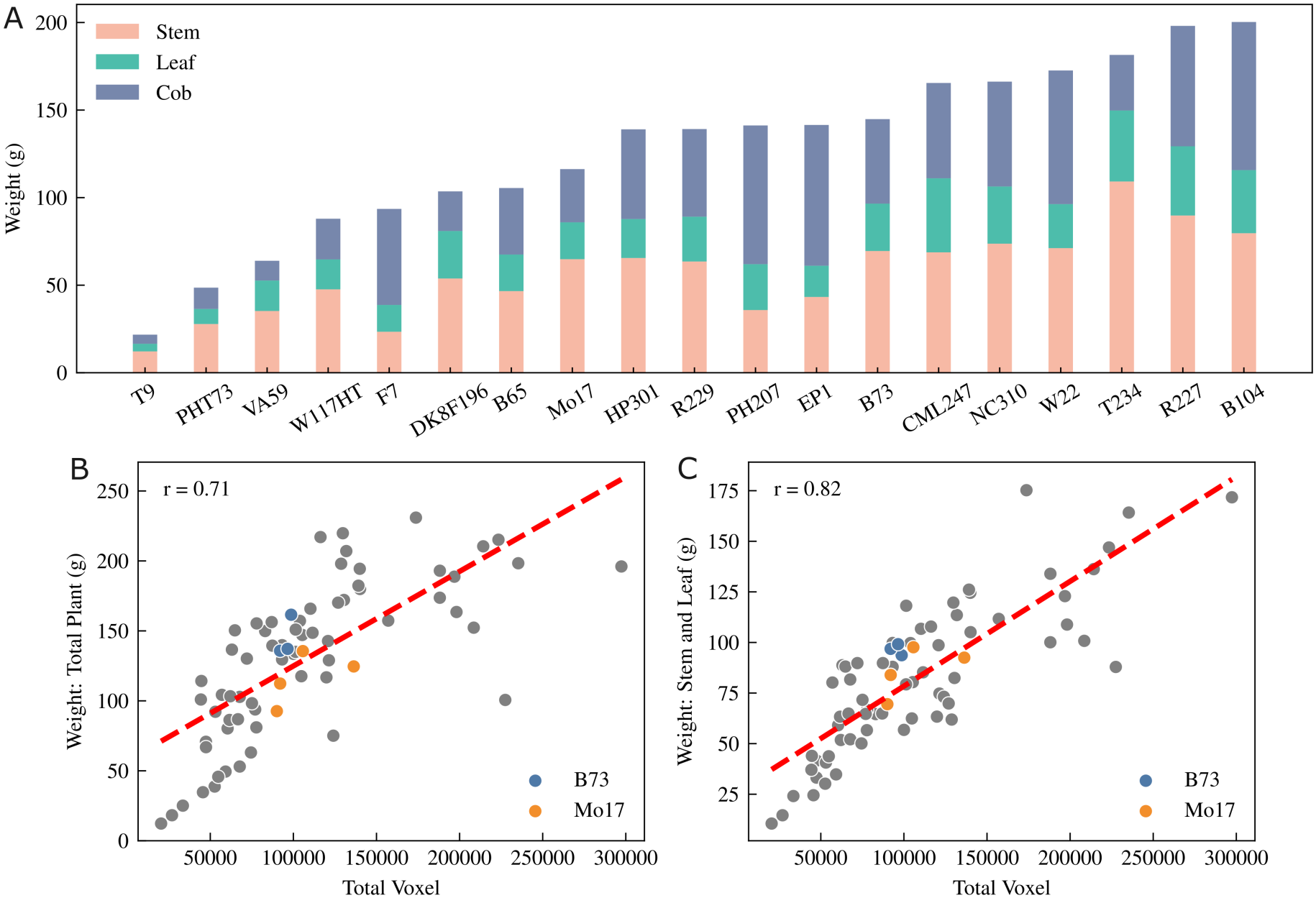
Dry biomass analysis and its relationship with 3D reconstruction metrics across maize genotypes. (A) Bar plot of mean dry weight per genotype partitioned into stem, leaf, and cob components across the 19 genotypes with surviving plants at harvest (all four T146 replicates died prior to harvest). (B) Scatter plot showing the relationship between maximum total voxel count and total dry weight (cob, leaf, and stem) across individual plants (*r* = 0.71). (C) Scatter plot showing the relationship between maximum total voxel count and combined stem and leaf dry weight across individual plants (*r* = 0.82). In (B) and (C), B73 is highlighted in blue, Mo17 in orange, all other genotypes are shown in gray, and red dashed lines indicate linear regression fits.

Previous studies using 2D imaging have reported correlations between image-derived plant size measurements and dry biomass (Ge et al., 2016; Liang et al., 2018). Here, we examined the relationship between the maximum total voxel count observed for each plant throughout the imaging period and its endpoint dry biomass. Total voxel count showed a strong positive correlation with total plant dry mass (*r* = 0.71; Figure 5B), whereas an even stronger positive correlation was observed with combined stem and leaf dry weight (*r* = 0.82; Figure 5C). This association suggests that voxel-derived plant volume effectively captures variation in vegetative biomass. The lower correlation with total plant dry mass may partly reflect cob biomass, which contributes substantially to dry weight but relatively little to total voxel count. B73 and Mo17 fell within the main distribution for both relationships, representing intermediate phenotypes within the genotype panel.

To characterize canopy architecture at a finer scale, we extracted structural traits from 3D skeletonized maize reconstructions, including leaf angle, leaf internode distance, and phyllotaxy (Figure 6). Mean leaf angle dynamics varied considerably among genotypes throughout development (Figure 6A). During early vegetative stages (15–30 DAP), most genotypes maintained relatively stable leaf angles around 40–50°. After 30 DAP, leaf angle trajectories began to diverge among genotypes; in some genotypes, mean leaf angle reached 70–90° by 50 DAP, whereas others remained erect. For example, Mo17 exhibited a gradual increase from approximately 45° to 75°, whereas B73 remained relatively stable at approximately 45–55° throughout this period.

**Figure 6.**
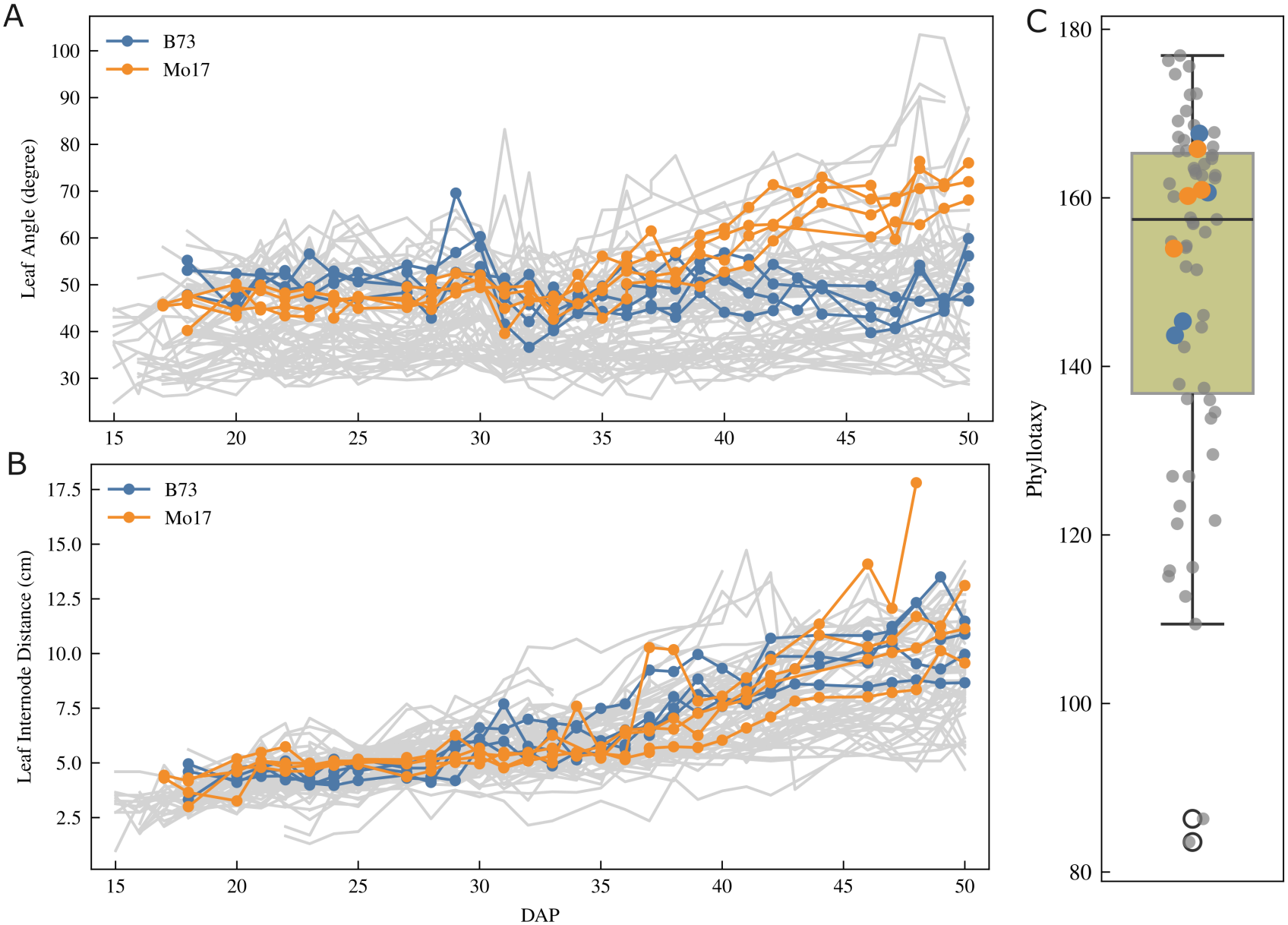
Structural traits extracted from 3D skeletonized maize reconstructions. (A) Temporal dynamics of mean leaf angle across all available leaves between 15 and 50 DAP. (B) Mean leaf internode distance estimated from 3D skeleton models. (C) Box plot of the median of the four phyllotaxy angles among the lowest five leaves at 22 DAP across individual plants. B73 is highlighted in blue, Mo17 in orange, and all other genotypes are shown in gray.

Changes in leaf internode distance were also tracked alongside plant elongation. Mean leaf internode distance increased over time across genotypes (Figure 6B), with earlier lower leaves separated by shorter internodes and later-emerging upper leaves spaced farther apart. This pattern was more pronounced in Mo17 than in B73 at later stages. To assess phyllotaxy variation, we analyzed leaf arrangement at 22 DAP using the four phyllotaxy angles derived from the lowest five leaves, which theoretically remain fixed after the fifth leaf emerges (Figure 6C). Substantial variation in median phyllotaxy angles was observed across genotypes.

Representative 3D skeletons of B73 and Mo17 at 47 DAP showed distinct leaf architectures (Figure 7A–B). To evaluate how greenhouse-derived leaf angles corresponded to field phenotypes, we compared the mean angles of the upper four leaves derived from 3D reconstructions with manually measured field leaf angles from the same genotypes grown in the 2020 Nebraska (NE2020) field trial (Mural et al., 2022). Correlations between greenhouse-derived and field-measured leaf angles were calculated at each time point from 15 to 50 DAP. Five genotypes (EP1, F7, PHT73, T9, and CML247) lacked corresponding field measurements and were excluded from these correlation analyses. Two additional genotypes lacked valid greenhouse-derived leaf angle measurements at 47 DAP, leaving 13 genotypes with valid paired greenhouse and field leaf angle measurements at this time point. Correlations varied substantially across developmental time points, ranging from *−*0.19 to 0.84 (Figure 7C). The highest correlation was observed at 47 DAP (*r* = 0.84), and the corresponding scatter plot (Figure 7D) shows a strong positive relationship between greenhouse-derived and field-measured leaf angles at this time point.

**Figure 7.**
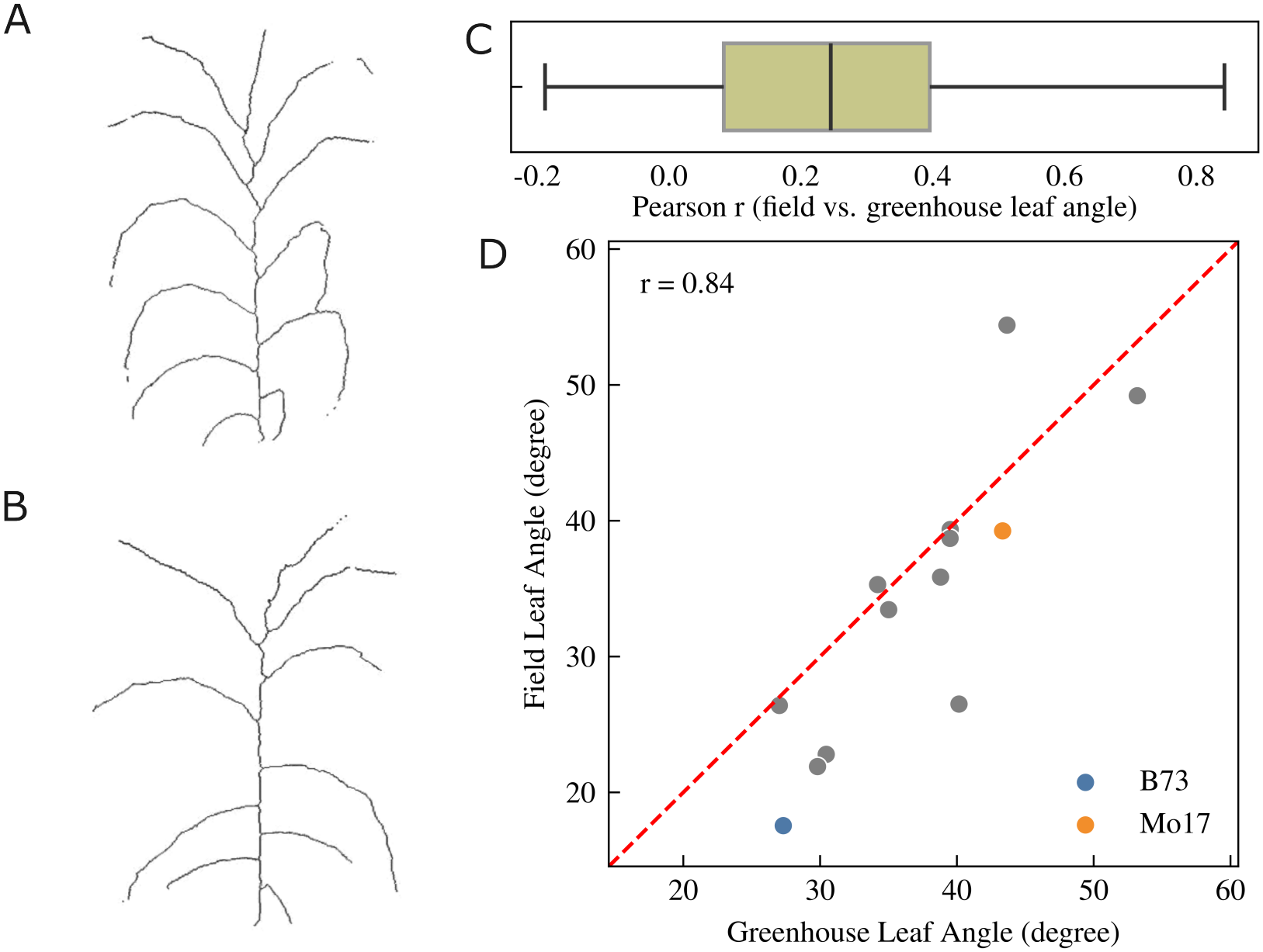
Correlation between 3D reconstruction-derived and field-measured leaf angles. (A–B) Representative 3D plant skeletons of B73 (A) and Mo17 (B) at 47 DAP. (C) Box plot showing correlations between mean leaf angles (from the upper four leaves) extracted from 3D reconstructions between 15 and 50 DAP and field-measured leaf angles of the same genotypes. (D) Scatter plot at 47 DAP, representing the strongest correlation between 3D-derived and field measurements (*r* = 0.84). The red dashed line represents the 1:1 reference line; B73 is highlighted in blue, Mo17 in orange, and all other genotypes are shown in gray.

## Limitations

The current 3D reconstruction via voxel carving has several limitations. Rotation-induced plant movement during turntable imaging can reduce reconstruction quality for tall plants, particularly for upper leaves and tassels, while increasing canopy complexity, leaf drooping, and senescence make skeleton extraction more difficult at later developmental stages. Skeleton-derived leaf angle and internode distance exhibited greater short-term fluctuations than plant height estimated directly from 2D RGB images (Figures 2A and 6A–B),likely reflecting additional uncertainties introduced during 3D reconstruction and skeleton extraction. Therefore, short-term changes in these traits should be interpreted with caution. These limitations should be considered when using the reconstructed data, and they also present opportunities for developing improved reconstruction approaches using the released multi-view RGB images.

## Re-use Potential

This dataset supports both biological and computational re-use. For each imaging session of an individual plant, RGB images were collected from ten side views and one top view at a resolution of 4,383 × 6,756 pixels, providing sufficient spatial detail to study fine-scale plant morphology. In addition, high-frequency imaging from vegetative growth through reproductive development extends this detailed morphological information into the temporal dimension. Corresponding 3D voxel reconstructions and plant skeletons are also provided. Beyond the traits reported here—including leaf angle, phyllotaxy, and leaf internode distance—these reconstructions enable the extraction of additional morphological and architectural traits.

Many of the genotypes included in this dataset are widely used reference lines in maize research. Their longitudinal phenotypic records under controlled greenhouse conditions may therefore serve as standard reference phenotypes for other studies that include the same genotypes.

The original multi-view RGB images make it possible to apply alternative 3D reconstruction methods to the same plants and directly compare the resulting models with the reconstructions provided here. Although the voxel-carving approach used in this study generated consistent 3D representations from calibrated multi-view images, reconstruction became more challenging as plants grew larger and leaves increasingly overlapped. Because images and reconstructed outputs are available across developmental stages, the dataset can also be used to evaluate how different reconstruction methods perform as plant structure becomes more complex. The 11-view image sets further allow testing of how reconstruction quality changes when fewer viewing angles are used. Manual anthesis dates and endpoint dry biomass measurements provide independent biological reference phenotypes for validating traits extracted from the images and reconstructed structures.

## Data Availability

The raw RGB images, reconstructed 3D models, and derived phenotypic data are publicly available at https://doi.org/10.71964/143.

## Code Availability

Code used for image processing, 3D reconstruction, skeleton-based trait extraction, and downstream analyses is available at https://github.com/agryji08/gic-analysis/releases/tag/v1.0.0. Previously published methods and software used in the workflow are cited in the corresponding Methods sections.

## Author contributions

All authors contributed to the conception and design of the experiments. Z.J. conducted the experiments and analyzed the data. Z.J. and J.C.S. drafted the manuscript. All authors contributed to editing and approved the final manuscript.

## Acknowledgements

The authors thank the staff of the Greenhouse Innovation Center at the University of Nebraska–Lincoln for their assistance with plant cultivation and automated phenotyping.

